# Probing for bioavailable nitrification inhibitors in rhizosphere soil using a bioluminescent *Nitrosomonas europaea* bioreporter

**DOI:** 10.64898/2026.12.01.770410

**Authors:** Jonathan L. Sølve, Annika G. Eising, Iván Jáuregui, Han Liu, Charlotte V. Holm, Kenneth Madriz-Ordenana, Mette H. Nicolaisen, Cécile Gubry-Rangin, Hans Thordal-Christensen, Kristian K. Brandt

## Abstract

Biological nitrification inhibition (BNI) is a nature-based solution for mitigating nitrogen losses and nitrous oxide emissions from agricultural soils. Recently, the BNI trait was introduced into modern wheat (*Triticum aestivum L.*) cultivars from the perennial grass *Leymus racemosus*, paving the way for breeding novel elite BNI-wheat lines and increasing demand for high-throughput BNI phenotyping of wheat germplasm. Previously reported high-throughput BNI phenotyping platforms rely on hydroponic systems, which bear little resemblance to the soil environment. Using a recombinant bioluminescent strain of the bacterial ammonia oxidizer *Nitrosomonas europaea*, we report the development of a high-throughput, solid-phase contact bioreporter assay to quantify effects of bioavailable nitrification inhibitors in rhizosphere soil. The bioreporter assay consistently differentiated between Roelfs-BNI and non-BNI Roelfs parent wheat lines at the seedling stage (Zadoks 12–13). Roelfs-BNI inhibited the bioreporter by 23–30%, whereas the non-BNI parent line showed near-zero inhibition relative to no-plant control. Two additional BNI-wheat lines, Vorobey-BNI and Borlaug-BNI, were identified as BNI phenotypes. Consistent with previous studies in wheat at later growth stages, BNI activity increased with NH_4_^+^ application and was significant only in N-fertilized soil. The developed soil-based BNI phenotyping platform holds promise for rapid germplasm selection in global BNI-crop breeding programs. It may also play an important role in mechanistic soil studies of the BNI phenomenon, and its environmental regulation, due to its ability to directly report on the presence of bioavailable nitrification inhibitors in soil.

**Importance:** Biological nitrification inhibition (BNI) is a natural process in which certain plants release biological nitrification inhibitors (BNIs) from their roots. In agriculture, BNI crops have the potential to increase fertilizer N use efficiency while reducing N leaching and N_2_O emissions. Consequently, BNI has become an attractive breeding target for the next generation of high-yielding, climate-smart crops. As an alternative to hydroponics-based test systems, we developed a novel, high-throughput, solid-phase contact *Nitrosomonas europaea* bioreporter assay for soil samples. As a proof-of-concept, we demonstrate that seedling rhizosphere soil collected from a previously verified BNI-wheat line consistently inhibited the bioreporter and that the bioreporter assay successfully distinguished BNI- from non-BNI wheat lines. The assay’s major advantages are that it directly reports on BNI effects mediated by bioavailable BNIs in rhizosphere soil and allows rapid, resource-efficient, standardized BNI phenotyping of plant germplasm. In addition, the developed whole-cell bioreporter assay also holds promise as a sensitive, single-species assay for ecotoxicological assessment of chemicals in soil.

## Introduction

In cropland soil, nitrification is a key driver of nitrous oxide (N_2_O) emissions and nitrogen (N) fertilizer losses, adversely affecting climate, environmental quality, and agronomic performance (1, 2). The first step in nitrification is carried out by nitrite-producing ammonia-oxidizing bacteria (AOB) or archaea (AOA) and by nitrate-producing ammonia-oxidizing bacteria (comammox) (3, 4). Synthetic nitrification inhibitors (SNIs) targeting ammonia oxidizers have been used in agriculture to reduce N losses for more than a century, but the degree of environmental and health risks associated with their use is uncertain, and they have not been widely adopted by farmers in most countries due to high costs (5). Thus, biological nitrification inhibition (BNI) has gained attention as an alternative, germplasm-based technology to increase N retention in agricultural soils and mitigate climate change (6–8). Plants expressing the BNI trait exude biological nitrification inhibitors (BNIs) from their roots, and this trait can be phenotypically expressed in response to environmental factors such as ammonium (NH_4_^+^) or the presence of ammonia oxidizers (9–12). Using the perennial wild grass *Leymus racemosus* as a donor, the BNI trait has recently been bred into elite spring wheat cultivars, resulting in novel BNI-wheat lines carrying a translocated *L. racemosus* chromosome fragment (13). This breakthrough has sparked renewed interest in BNI as a breeding target at a global scale (14–16). Additionally, BNI-active wheat landraces have been identified, broadening the potential donors of the BNI trait in breeding efforts (17, 18).

Biological nitrification inhibition in soil can be assessed by a range of complementary methodologies targeting the activity or population sizes of indigenous soil ammonia oxidizers, but in principle these methods cannot distinguish between direct effects, as caused by root-exuded BNIs, and indirect effects, as caused by confounding factors unrelated to BNIs, e.g. plant uptake of NH_4_^+^ and acidification of the rhizosphere (7). Hence, early reports of plants suppressing nitrification via the release of nitrification-inhibiting compounds were debated until clear evidence for BNI was provided via hydroponics-based studies that causally linked the presence of plant root-derived compounds to the inhibition of nitrification in pure cultures of ammonia oxidizers (11, 19, 20). Subsequent BNI plant breeding efforts (i.e. BNI germplasm selection) have relied extensively on soilless hydroponics-based systems to grow plants, followed by collection of root exudates for BNI phenotyping via *in vitro* toxicity testing with representative strains of AOB or AOA (13, 16–18, 21). These liquid-sample assays all target AOB or AOA activity and quantify BNI activity by comparing samples derived from contrasting plant germplasm against corresponding experimental controls.

While hydroponic test systems offer clear advantages for BNI research, e.g. by allowing the identification of specific BNI compounds released from roots and the testing of exudate effects on a single species of ammonia-oxidizer, they also have limitations. Notably, the bioavailability of BNIs, governed by root exudation dynamics and environmental fate processes (such as sorption and degradation), will differ markedly between hydroponics and more realistic soil-based systems. Thus, it may be argued that BNI phenotyping should ideally be performed directly in rhizosphere soil. Hence, there is a vacant ‘niche’ for BNI phenotyping assays that directly probe for bioavailable BNIs in rhizosphere soil at realistic plant growth conditions. Presently, the availability of whole-cell bacterial bioreporters constructed in ammonia oxidizers is limited to a few bioluminescent transgenic *Nitrosomonas* strains (22, 23). One of these strains is a bioluminescent (*luxAB*) transgenic bioreporter of *N. europaea* (pHLUX20), previously used in hydroponic-based experiments to identify BNI compounds and quantify BNI activity in several major crops, including sorghum, maize, wheat, and *Brachiaria* grass (11, 13, 24–27). The same *N. europaea* bioreporter strain has also been used in soil systems to estimate the toxicity of linear alkylbenzene sulfonate surfactants and copper directly in soil samples (28, 29).

Using this bioluminescent *N. europaea* bioreporter strain, we aimed to develop a high-throughput BNI phenotyping assay for direct application in rhizosphere soil samples. First, we developed a high-throughput *N. europaea* bioreporter assay for liquid samples in 96-well microtiter plates. Secondly, we developed and validated a corresponding high-throughput solid-phase contact assay for soil samples and implemented the assay to establish a BNI phenotyping platform and validate its ability to differentiate BNI from non-BNI wheat lines in rhizosphere soil samples collected from wheat seedlings. Finally, we benchmarked the new soil-based BNI phenotyping platform against a recently published hydroponics-based protocol for high-throughput BNI phenotyping (18).

## Methods

### Media and culture conditions for bioluminescent (luxAB) N. europaea

A recombinant, bioluminescent strain of *N. europaea* ATCC 19718 (pHLUX20) was used as a whole-cell AOB bioreporter for nitrification activity assays (22). In brief, the AOB bioreporter contains a plasmid harboring the promoter region of the *N. europaea* hydroxylamine oxidoreductase gene (HAO) followed by the *luxAB* genes encoding the luciferase enzyme from *Vibrio harveyi* and a kanamycin acetyltransferase gene. The bioluminescence intensity produced is directly correlated to the stepwise oxidation of NH_4_^+^ to NO_2_^-^, generating reducing power (NAD(P)H) used in the light-generating (bioluminescence) luciferase reaction (22, 30). The bioreporter strain was cultured in an autotrophic AOB medium containing 7.56 mM NH_4_^+^ as described earlier (31), with the modification that kanamycin (25 mg L^-1^) was added and 1 mL trace element solution was prepared as described by Martens-Habbena et al. (32) (see Text S1). The medium was prepared from autoclaved stock solutions (121°C, 20 min), and the final medium was adjusted to pH 7.8 using 5M NaOH and filter sterilized (0.2 µm) before inoculation. Batch cultures for bioassays were set up in 250- or 500-mL polycarbonate Erlenmeyer shaker flasks with vented caps (VWR cat. no. 214-0449) containing 150 or 400 mL AOB medium, respectively, and inoculated with a late-exponential-phase culture (1% [vol/vol]). Cultures were incubated at 28 °C in the dark on a rotary shaker (200 rpm). Culture purity was tested by drop plating on ½-strength Reasoner’s 2A (R2A) agar plates (33).

### Development of high-throughput *N. europaea* bioreporter assay for liquid samples

The *N. europaea* bioreporter assay was first optimized for high-throughput performance using a sensitive luminometer (CLARIOstar Plus, BMG LABTECH, Ortenberg, Germany), enabling bioluminescence detection at relatively low cell densities in 96-well microtiter plates. In brief, bioreporter cells were harvested from late-exponential-phase cultures, 5 days after inoculation, when the NO_2_^-^ concentration reached 6.0–6.5 mM in the spent medium. Nitrite was measured colorimetrically (34). Cells were pelleted by centrifugation (swing buckets; 4,200 × g, 5 °C, 15 min), supernatant discarded, and the pellet was resuspended in NH_4_^+^-free AOB medium with 40 mM HEPES (CAS 7365-45-9) adjusted to pH 7.5 (hereafter referred to as NH_4_^+^-free medium; see Text S1 for details). The cell density (OD_600_) was adjusted to 0.05 (10 mm light path; spectrophotometer V-1200, VWR International Europe, Leuven, Belgium) unless otherwise stated. The bioreporter cell suspension was left in NH_4_^+^-free medium for 30-60 min (unless otherwise stated) in the dark at 28 °C on a shaker at 200 rpm (‘starvation phase’). Then, 100 µL aliquots of bioreporter cell suspension were transferred into each well of a white polystyrene 96-well microtiter plate (Thermo Scientific™ Nunc™ F96 MicroWell™ Plate, Fisher Scientific, Cat. No. 10346331**/**236105) using a multi-channel pipette. Subsequently, 50 µL of 37.5 mM (NH_4_)_2_SO_4_ (75 mM NH_4_^+^) solution prepared in NH_4_^+^-free medium was added by an automated pump one well at a time (well mode, 9 s between each well), and the plate was placed in the dark at 28 °C on a shaker (200 rpm) for 20 min to reactivate the cells (‘reactivation phase’). Incubations were initiated by adding 50 µL of the test sample, or corresponding controls (see below), to each well. Hence, the final assay was conducted in a volume of 200 µL at an OD_600_ of 0.025, corresponding to a final cell density and NH_4_^+^ concentration of approximately 7.35 × 10^8^ cells mL^-1^ and 18.75 mM, respectively. Test samples were incubated with active bioreporter cells at 28 °C in the dark with shaking (200 rpm). Following incubation (‘incubation phase’, 60 min unless otherwise stated), bioluminescence was measured in the CLARIOstar Plus plate reader at 28 °C for a duration of 5 s, starting 4 s after automated addition (well mode, 9 s between each well) of 25 µL 0.35% *n*-decanal (CAS 112-31-2) dissolved in 50% (v/v) ethanol in water. Bioluminescence was measured as relative light units (RLU) with Enhanced Dynamic Range enabled in the plate reader software. Absolute cell counts were determined by epifluorescence microscopy (See Text S2).

Test samples included the synthetic nitrification inhibitors allylthiourea (AT, CAS 109-57-9), 3,4-dimethylpyrazole phosphate (DMPP, CAS 202842-98-6), and root exudates from wheat lines (see below), all prepared in NH_4_^+^-free medium. In parallel with test samples, controls were included in all microtiter plates, including no-inhibition controls (i.e. NH_4_^+^-free medium), inhibition controls (0.88 µM allylthiourea in NH_4_^+^-free medium corresponding to 0.22 µM in the final 200 µL assay volume), and corresponding blanks without bioreporter cells to assess instrument background luminescence readings. The effect of ‘starvation phase’ (30–210 min), incubation time (6–60 min), cell density (5.7 × 10^6^ to 5.9 × 10^9^ cells mL^-1^), and sensitivity to synthetic inhibitors AT and DMPP were optimized and tested to achieve optimal and validated assay conditions.

### Development of high-throughput *N. europaea* bioluminescence solid-phase contact assay for soil samples

The optimized high-throughput *N. europaea* bioreporter assay for liquid samples in microtiter plates was subsequently used as a basis for establishing a solid-phase contact bioreporter assay for high-throughput assessment of bioavailable nitrification inhibitors (i.e. toxicants affecting nitrifiers) directly in soil samples. The novel solid-phase contact assay was inspired by a previous *N. europaea* bioreporter study on the bioavailability and toxicity of soil particle-associated linear alkylbenzene sulfonate surfactants (28), but the novel high-throughput bioreporter assay was performed in 96-deep-well plates (Fisher Scientific, Cat. No. 12566611). Initially, soil samples (250 mg; see below for soil selection) were placed in individual wells. Then, 250 µL of (NH_4_)_2_SO_4_ solution (56.0 mM NH_4_^+^) prepared in NH_4_^+^-free medium was added to each well, followed by the addition of 500 µL *N. europaea* bioreporter cell suspension (1.47 × 10^9^ cells mL^-1^; 30-60 min starvation phase). The bioreporter cell suspension was added sequentially to individual wells (9 s between wells) to account for timing differences during bioluminescence measurements in the plate reader, ensuring equal incubation time for each sample. Soil samples were incubated with the bioreporter cells at room temperature (22°C) in a rotary sample mixer at 25 rpm. Following incubation (60 min), the 96-deep-well plate was centrifuged (1,000 g, 22°C, 1 min) to pellet soil particles, and 200 µL of the supernatant was immediately transferred to a white flat-bottom 96-well assay plate using a multichannel pipette. The plate was heated to 28°C before bioluminescence was measured as described above. Each plate included three liquid-sample controls, as mentioned above. Soil blank samples (unplanted soil without bioreporter cells) were also included to monitor soil background luminescence. We assessed the relationship between cell density and bioluminescence and compared it with the liquid sample assay to validate a reliable signal in the soil assay and determine how well the bioluminescence signal was retained in the soil assay (i.e., potential signal loss due to soil in the assay).

As pH affects the activity (bioluminescence) of the bioreporter (28), the buffering capacity of the NH_4_^+^-free medium was verified. This was done by measuring pH following 1 h incubation with the following soil samples: blank soil (no bioreporter cells and no inhibitors), uninhibited control (bioreporter cells, no inhibitors), and soil spiked with 3,4-dimethylpyrazole (DMP, CAS 2820-37-3) (3.1 and 98.4 µg g^-1^ soil).

A dose-response experiment was carried out using the common synthetic nitrification inhibitor DMP. Soil was spiked with DMP using quartz sand as a carrier (35, 36). Specifically, 12.5 mg of autoclaved quartz sand (0.1-0.3 mm, 50-150 mesh) was placed into each well of a 96-deep-well plate (Fisher Scientific, Cat. No. 12566611). Ten µL of DMP dissolved in methanol was transferred to the sand particles, and the methanol was then evaporated in a fume hood for 2-3 hours. Tested concentrations of DMP were prepared from stock solutions in methanol by serial dilution with methanol. Adding methanol to sand and then evaporating it had no impact on bioluminescence in the soil assay compared with sand without methanol (data not shown). We then mixed the DMP-coated sand with 237.5 mg of air-dried soil using a sterile metal spatula, and adjusted soil moisture to 20% (w/d.w.) with autoclaved Milli-Q water. The resulting soil microcosms were covered with a lid and incubated for 3 hours in the dark at 22 °C before using them as samples in the solid-phase contact *N. europaea* bioreporter assay.

### Wheat cultivars and soil used for BNI phenotyping experiments

A total of 13 wheat lines were used in this study (Table 1). We used five spring wheat cultivars with the genetic potential for the BNI trait following translocation of an *L. racemosus* chromosome region (T3BL.3NsbS), alongside their corresponding parental lines lacking the *L. racemosus* translocation (non-BNI lines, hereafter referred to as ‘parent’ lines). These lines are collectively referred to as ‘CIMMYT lines’. Through hydroponic assessments, the Roelfs-BNI and Quaiu-BNI CIMMYT lines used here were previously confirmed to exhibit BNI activity relative to their parent lines, whereas the Navojoa-BNI line showed weak (non-significant) BNI activity (13, 37). The Roelfs-BNI line has further been demonstrated to confer a BNI effect in soil experiments as evidenced by reduced nitrifier abundances and NO_3_^-^ levels (38, 39). Additionally, two novel BNI-wheat lines from CIMMYT, Vorobey-BNI and Borlaug-BNI, were also tested. Hence, we considered Roelfs-BNI the only fully verified positive control for BNI among the five tested CIMMYT BNI lines.

**Table 1.** Wheat lines used in this study, including BNI-wheat (*Triticum aestivum* L.) lines, translocated with a *L. racemosus* chromosome region, and their respective parent lines, two landraces and one cultivar.

| Line ID | Pedigree details | BNI status | Source<sup>a</sup> | Ref. |
|---|---|---|---|---|
| Roelfs parent | ROELFS F2007 |  | CIMMYT |  |
| Roelfs-BNI | CSMONO3B//CS*2/LE.RA/3/CSPH/4/8*ROLF07 | Confirmed | CIMMYT | (13, 37–39) |
| Vorobey parent | VOROBEY |  | CIMMYT |  |
| Vorobey-BNI | CSMONO3B//CS*2/LE.RA/3/CSPH/4/6*VORB | Not determined | CIMMYT |  |
| Borlaug parent | BORLAUG 100 |  | CIMMYT |  |
| Borlaug-BNI | CSMONO3B//CS*2/LE.RA/3/CSPH/4/2*MUNAL/3*REDING/5/3*REDING | Not determined | CIMMYT |  |
| Navojoa parent | NAVOJOA M2007 |  | CIMMYT |  |
| Navojoa-BNI | CSMONO3B//CS*2/LE.RA/3/CSPH/4/6*NAVJ07 | Not confirmed | CIMMYT | (13) |
| Quaiu parent | QUAIU #1 |  | CIMMYT |  |
| Quaiu-BNI | CSMONO3B//CS*2/LE.RA/3/5*QUAIU/4/QUAIU #1 | Confirmed | CIMMYT | (13) |
| Persia 44 | Landrace | Confirmed | AGG | (17, 18) |
| Persia 68 | Landrace | Confirmed | AGG | (17, 18) |
| LG Skyscraper | Cassius/NAWW29//KWS Santiago |  | SPB | (17, 18, 40) |

<sup>a</sup>BNI-wheat and corresponding parent lines were obtained from the International Maize and Wheat Improvement Center (CIMMYT; Texcoco, Mexico), Persia lines were obtained from the Australian Grains GeneBank (AGG; Horsham, Australia), and Skyscraper from Sejet Plant Breeding (SPB; Horsens, Denmark).

The landraces Persia 44 (AGG28170WHEA1) and Persia 68 (AGG28178WHEA1), previously demonstrated as BNI phenotypes in hydroponics-based experiments, and the commercial wheat cultivar LG Skyscraper, previously shown to be a non-BNI line, were also included as reference wheat lines (Table 1). The presence of the *L. racemosus* chromosome fragment in CIMMYT BNI-wheat lines was confirmed using the *Leymus*-specific PCR markers Lr1–21 according to Edet et al. (41) (Fig. S1). All wheat lines were propagated for seed production in a greenhouse (19–21/15–17 °C, day/night, 65% relative humidity, 14 h photoperiod).

Soil was collected from an agricultural field at the University of Copenhagen experimental farm, Taastrup, Denmark (Field 26, 55.673673°N, 12.288994°E) according to standardized guidelines (36). In brief, soil was collected at a depth of 5–25 cm from three different locations in the field and mixed before storage in air-permeable containers at 4 °C in the dark for up to 3 months after collection (July or November 2025). The soil was a loamy sand texture, with an organic carbon content of 1.6%, and pH_water_ of 6.4 (42). Spring barley and oats had been grown in rotation for the past two years with inorganic fertilizers (NPKS [21-3-10-4] at 425 kg ha^-1^ and NS [27-4] at 100 kg ha^-1^ applied once a year). Collected soil was spread in a thin layer and air-dried at room temperature for 24 h, followed by sieving (2 mm). The final soil moisture was 7–8% (w/d.w.). Prior to growth chamber experiments, (NH_4_)_2_SO_4_ was applied to the soil. To ensure consistent and homogeneous NH_4_^+^-N application, the sieved soil was spread in a thin layer in a tray, and the moisture was increased to 11% (w/d.w.) by repeatedly spraying the soil with (NH_4_)_2_SO_4_ solution and gently mixing the soil, while continuously weighing the tray. To optimize conditions for BNI phenotyping, we tested three application doses of NH_4_^+^-N (0, 61.5, and 123 µg N g^-1^ soil) using Vorobey-BNI and Roelfs-BNI, along with their respective non-BNI parental lines. Homogeneous soil distribution of NH_4_^+^ was confirmed by measuring 2M KCl-extractable NH_4_^+^ (see Text S3).

### Soil-based BNI phenotyping experiments in growth chambers

To maximize the high-throughput capacity of our BNI phenotyping platform, we collected rhizosphere soil from wheat seedlings grown in small pots. Homogeneously germinated seeds were selected following pre-germination in Petri dishes with moist tissue paper for two to three days. Pots (7 × 7 cm square surface, 8.0 cm tall) were bottom-lined with polyamide mesh (50 × 50 µm masks, mesh 307; Sintab, Cat. No. 6111-005043) and filled with 90 g of NH_4_^+^-fertilized soil (123 µg NH_4_^+^-N g^-1^ soil, unless otherwise stated). Subsequently, each pot received three germinated seeds (technical replication), which were placed in a triangular arrangement 2.0–2.5 cm apart, approximately 0.5 cm below the soil surface. Pots with wheat seedlings (*n* = 6–8; one pot with three seedlings considered one biological replicate) and corresponding no-plant controls (*n* = 6–8; biological replicates) were individually placed in Petri dishes. After setup, pots were watered individually with deionized water from below. Pots were left to reach maximum water-holding capacity, and excess water was drained. Watering was repeated at approximately three-day intervals, with the final watering ∼48 h before soil sampling. Plants were maintained in a growth chamber at 21/18 °C (day/night), 65% relative humidity, under a 14 h photoperiod with a photon flux density of 250 µmol m⁻² s⁻¹. The position of the pots in the growth chamber was randomized after 0 and 4 days, i.e. twice during the plant growth period.

Rhizosphere soil was collected when plants reached Zadoks growth stage (Zadoks) 12–13, eight days after seeds were transplanted into the soil. Plants were gently removed from pots, and roots were shaken to remove the bulk soil. The rhizosphere soil was subsequently collected by submerging the roots in 10 mL of autoclaved Milli-Q water for 2 min, followed by repeated dips to wash off soil from the root surface. For the no-plant controls, bulk soil was homogenized and sampled (*c.* 6 g wet weight) in 10 mL of autoclaved Milli-Q water. To preserve root exudates, all samples were flash-frozen in liquid N within 60 s after the rhizosphere soil was removed from the root and placed at -80 °C before lyophilization (CoolSafe 100-9 Pro, LaboGene, Allerød, Denmark) to complete dryness. Lyophilized soil samples were stored at -20 °C in darkness until solid-phase contact bioreporter analysis. Immediately prior to analysis, the freeze-dried soil samples were homogenized by vortexing at maximum speed for 10 s and vigorously shaking by hand, after which 250 mg subsamples were used in the *N. europaea* bioluminescence solid-phase contact assay for soil samples as described above. See Fig. 1 for a diagram of the soil-based BNI phenotyping platform workflow.

**Figure 1.**
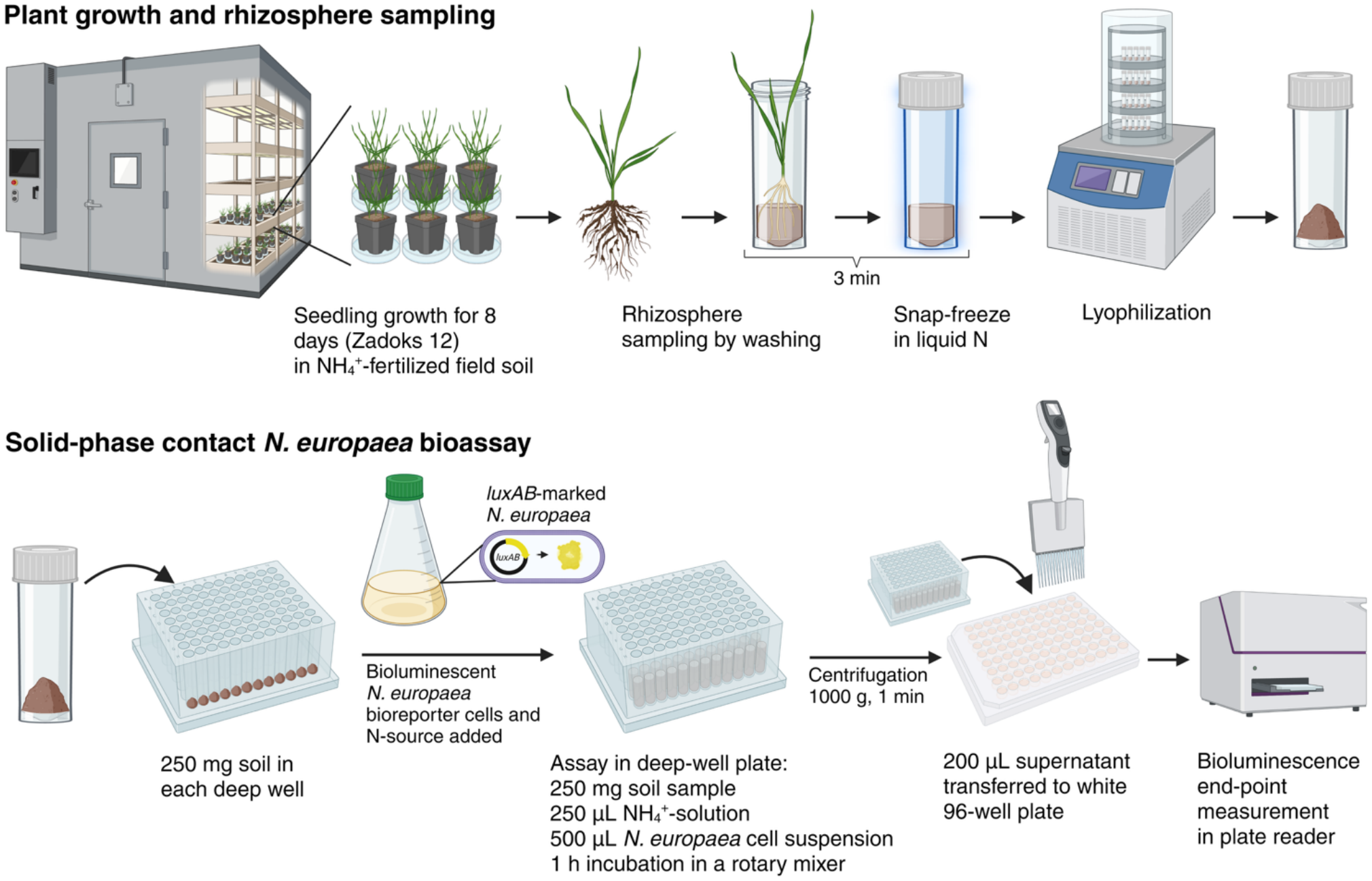
Workflow of soil-based high-throughput BNI phenotyping platform. The workflow is split into two parts: plant growth, rhizosphere sampling, and processing (top), and the solid-phase contact bioassay using the *N. europaea* bioreporter (bottom).

### Hydroponics-based BNI phenotyping

To benchmark our novel soil-based BNI phenotyping platform against an established hydroponics-based high-throughput BNI phenotyping platform, wheat seedlings were grown and sampled as described previously (18). In brief, plants were grown collectively in a hydroponic tank containing half-strength Hoagland medium (renewed weekly) until reaching Zadoks growth stage 20–23 (∼21 days after seed germination). Before root exudate collection, all plants were pretreated by placing them in 1 mM NH_4_Cl for 60 min (‘NH_4_^+^ shock’), followed by a thorough rinse with deionized (DI) water.

Root exudate sampling was conducted over two consecutive days. On the first day, sample collection was performed in DI water after an ‘NH_4_^+^ shock’ as described previously (18), and plants were discarded after sampling. On the second day, using different plants, an ‘alternative protocol’ using 1 mM NH_4_Cl as the root exudate collection medium was tested. The latter ‘alternative protocol’ was not previously tested and required desalting of root exudate samples prior to bioreporter analysis (see below). For both treatments, single plants were transferred to polystyrene bottles containing 110 mL of the respective collection solution (i.e. DI or 1 mM NH_4_Cl) under continuous aeration. For each genotype x collection medium combination, five independent biological replicates were collected. No-plant controls were obtained following the exact same protocol, but without plants.

The collected root exudates were processed according to their respective collection media. Exudates sampled in DI water were processed exactly as described by Jáuregui et al. (18), whereas those sampled in 1 mM NH_4_Cl were subjected to salt precipitation as described previously (43). All samples were subsequently lyophilized and resuspended in 100% HPLC-grade methanol. Subsamples for bioreporter analysis were dried under vacuum in a SpeedVac (35 °C, 6 mbar), redissolved in 99.9% DMSO, and then NH_4_^+^-free medium was added. Root exudates were concentrated 21-fold in assays relative to the collection volume for samples collected in DI water. However, root exudates collected in NH_4_Cl showed large variability within plant genotypes at 21-fold concentration in the assay; therefore, a 6-fold concentration was used for these samples.

Bioreporter analysis was carried out as described above for ‘*N. europaea* bioreporter assay for liquid samples’ except that samples were sonicated for 5 min immediately before use in the bioreporter assay. The final DMSO concentration in the assay was 0.3% (v/v).

### Data analysis

All bioluminescence data were corrected for background by subtracting RLU values measured in blanks without bioreporter cells before data analysis. Nitrification inhibition was calculated as the reduction of bioluminescence (RLU) in test samples relative to control treatments without inhibitors. Test samples either consisted of liquid or soil with known concentrations of nitrification inhibitors (e.g., AT or DMP) or rhizosphere soil, while corresponding controls had no inhibitors or unplanted soil, respectively (see results). The following equation was used:

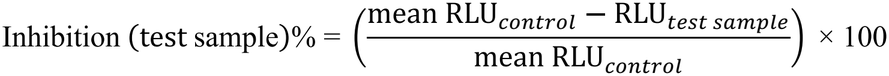

Controls were always included in each microtiter plate to account for plate-to-plate variability, and inhibition (%) of samples was calculated relative to plate-specific controls.

All data analysis was performed in R v4.6.0 (44). Dose-response curve analysis was performed using the *drc* v3.0-1 package (45), including log-logistic model fitting, IC_50_ estimation (the concentration of a compound resulting in 50% inhibition), and data visualization. All other statistical analyses and data visualization were performed using the R packages *car* v3.1.5 (46), *emmeans* v2.0.3 (47), *multcomp* v1.4.30 (48), and *ggplot2* v4.0.3 (49) for linear modeling and contrasts. One-way ANOVA (Tukey-adjusted HSD) was used to assess the effects of cell density on AT and DMPP sensitivity at specific concentrations. Homogeneity of variance was generally met, except for 0.1 µM AT at 3.68×10⁸ cells/mL, but it was retained for consistency.

Within each experiment, all wheat lines were compared with the no-plant control using two-sided Dunnett’s tests. Planned pairwise contrasts were used for comparing BNI- and corresponding non-BNI parent lines. When variance was homogeneous, one-way ANOVAs with pooled variances across all wheat lines were fitted for each experiment (factor being Wheat line), and Holm-adjusted planned pairwise comparisons (Student’s *t*-tests) were drawn from them. In the NH_4_^+^-dose optimization experiment the assumption of homogeneous variance was not met and planned within-dose contrasts were therefore carried out using Welch’s *t*-test (Holm-adjusted). Additionally, global effects were examined in the NH_4_^+^ dose experiment (factors being Wheat line and N dose), and for assessing experimental reproducibility across three independent experiments with the Roelfs-BNI and parent lines (factors being Wheat line and Experiment), using two-way ANOVA.

## Results

### Development of a high-throughput *N. europaea* bioreporter assay for liquid samples

Multiple parameters were optimized for the assay, including the duration of the starvation phase the assay incubation time, and the cell density. To establish a stable, steady-state baseline cell activity before exposure to test samples, the resuspended, cell density-adjusted bioreporter cell suspensions were pre-incubated without ammonium (‘starvation phase’). However, the duration of the ‘starvation phase’ varied among test samples, in part because the well-mode bioluminescence measurement scheme required quantifying bioluminescence over a fixed time interval after automated pump administration of decanal to each well in the 96-well plates. To test whether bioreporter assay performance was affected by the duration of the starvation phase, we conducted a dose-response experiment with AT, which inhibited bioluminescence in a dose-dependent manner (Fig. 2A). Importantly, the observed dose-response relationships were insensitive to the duration of the ‘starvation phase’ between 30 and 210 min.

**Figure 2.**
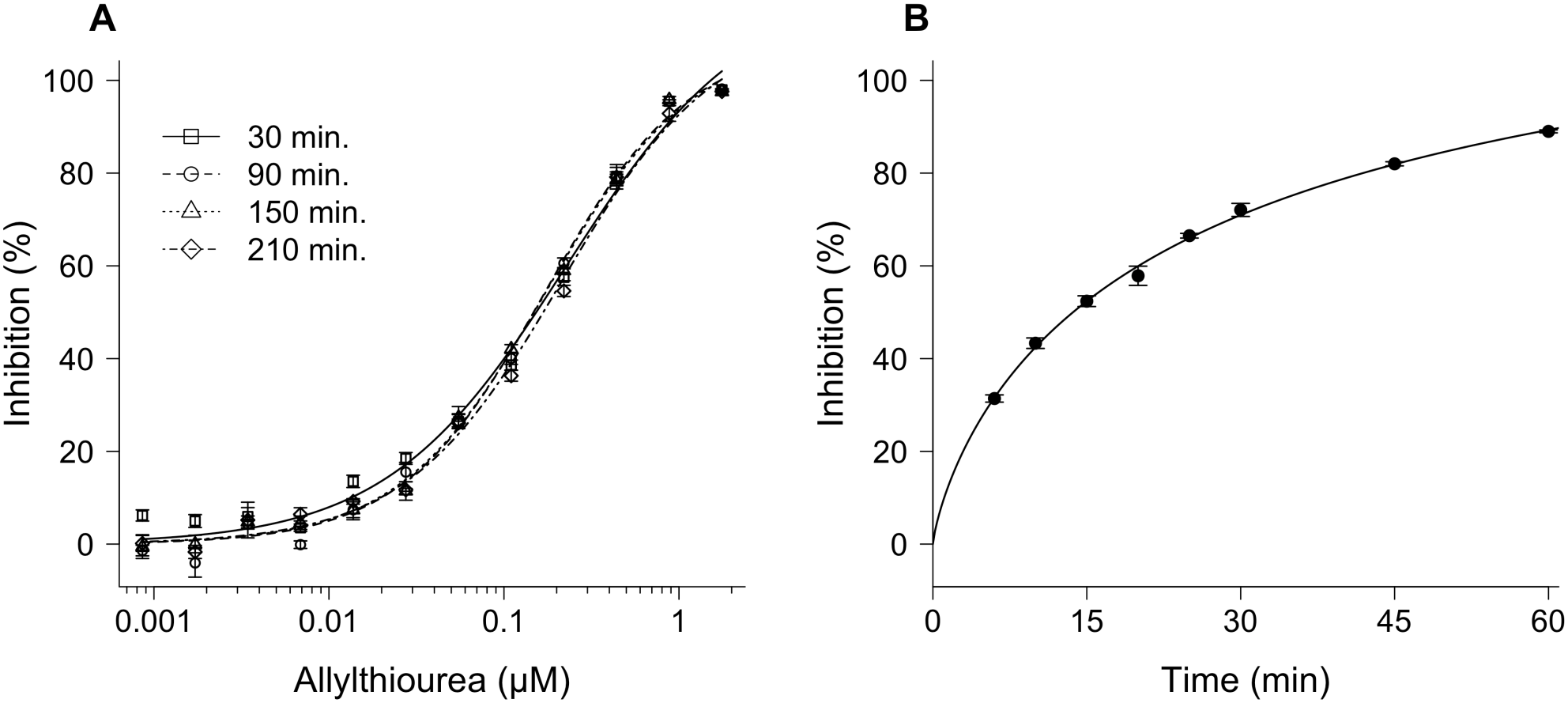
Inhibition of *N. europaea* bioreporter activity following exposure to the nitrification inhibitor allylthiourea (AT) in liquid sample assays. (**A**) AT dose-response curves (30 min incubation phase) using *N. europaea* cells pre-incubated in medium without NH_4_^+^ (‘starvation phase’) for 30, 90, 150 or 210 min. (**B**) Effect of incubation time (30 min starvation phase) on bioreporter activity at a single dose of AT (0.22 µM). Inhibition (%) was calculated from bioluminescence measurements in liquid medium with AT relative to corresponding controls without AT. Means ± standard errors (**A**, *n* = 4 and B, *n* = 3) are shown. Lines represent log-logistic regression model curve fits.

By contrast, the inhibition of the *N. europaea* bioreporter cells increased progressively with incubation time when exposed to a single dose of AT (0.22 µM) during 6 to 60 min, reaching ∼90% inhibition after 60 min (Fig. 2B). Incubation times longer than 60 min were associated with greater bioluminescence and variability among replicate samples at higher cell density (Fig. S2). Hence, we chose a 60 min incubation time as the standard for all subsequent experiments.

In the absence of inhibitors, bioluminescence was linearly correlated with cell density up to a cell density of 2.94 × 10^9^ cells mL^-1^ (corresponding to an OD_600_ = 0.05; R^2^ > 0.998), implying that the average cell-specific bioluminescence (i.e. relative light units cell^-1^) remained constant (Fig. S3). By contrast, cell-specific bioluminescence progressively declined at higher cell densities, indicating suboptimal conditions for the bioreporter cells or quenching of the bioluminescence signal (Fig. 3A).

**Figure 3.**
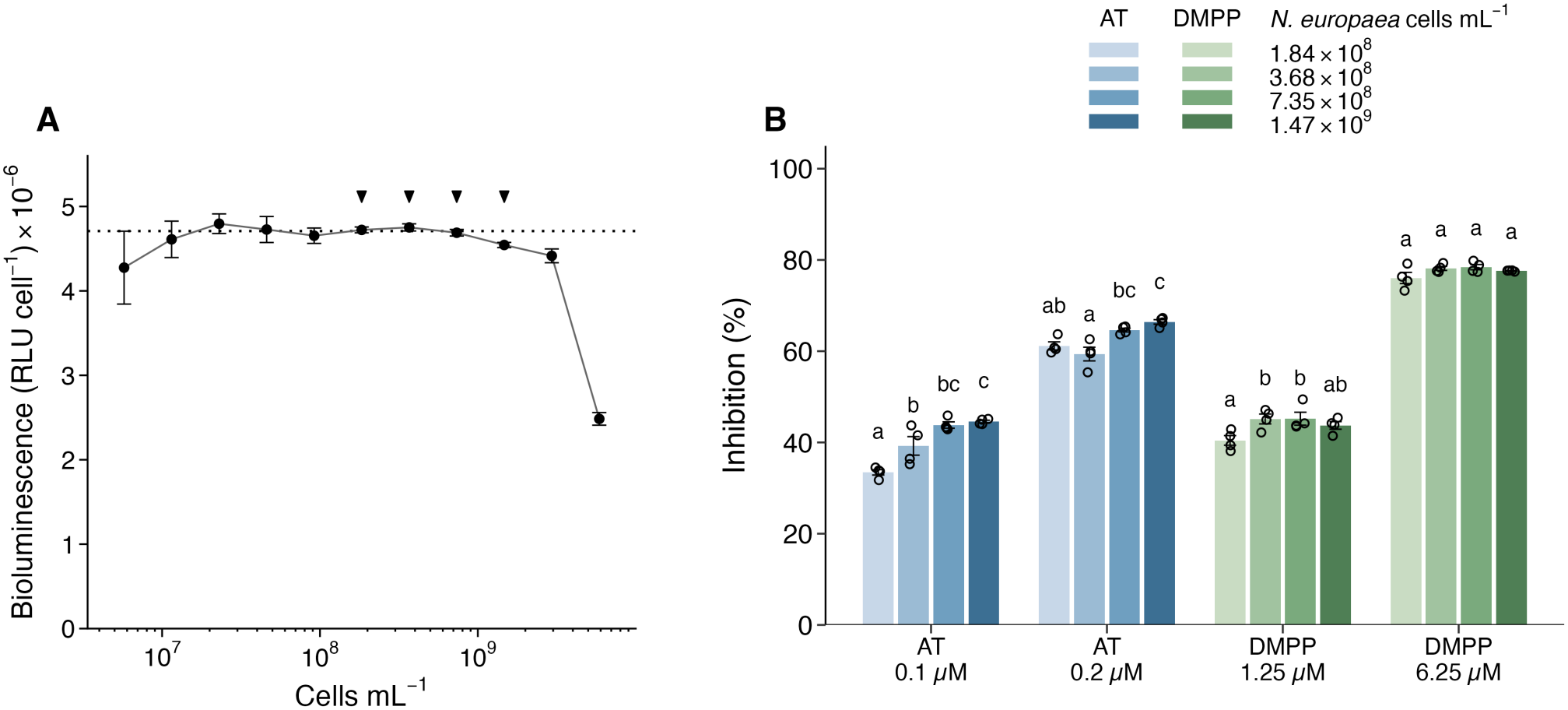
Influence of cell density on *N. europaea* bioreporter activity (bioluminescence) in liquid sample assays. (**A**) Cell-specific bioluminescence as affected by cell density (means ± standard errors are shown, *n* = 5); the line represents the average per-cell bioluminescence between 2.30 × 10^7^ and 7.35 × 10^8^ cells mL^-1^. Arrowheads mark the cell densities tested in panel B. (**B**) Bioluminescence inhibition as affected by two synthetic nitrification inhibitors at different bioreporter cell densities. Inhibition (%) was calculated from bioluminescence measurements in liquid medium with AT or DMPP relative to corresponding controls without inhibitors. Means ± standard errors are shown (*n* = 4). Letters denote statistically significant differences (*P* < 0.05). Abbreviations used: AT, allylthiourea; DMPP, dimethyl pyrazole phosphate.

The bioreporter assay sensitivity was then tested with two known synthetic nitrification inhibitors at four cell densities supporting maximal cell-specific bioluminescence. The assay tended to be slightly more sensitive at higher bioreporter cell densities when tested with AT (Fig. 3B), whereas cell density had even less impact on assay sensitivity when tested with DMPP (Fig. 3B). At a cell density of 7.35 × 10^8^ cells mL^-1^, IC_50_ values for AT and DMPP were estimated to 0.10 and 1.26 µM, respectively (Fig. S4).

### Adapting the *N. europaea* bioreporter assay to high-throughput soil sample testing

In the absence of inhibitors, bioluminescence was easily detectable in the analyzed soil-derived samples. Background luminescence readings (no bioreporter cell added) did not differ markedly between the liquid sample assay (35.5 ± 2.6 RLU, *n* = 4) and the soil assay (30.5 ± 2.6 RLU, *n* = 4), ensuring an acceptable bioreporter signal-to-noise ratio (136 ± 24 SE, *n* = 4). Bioluminescence increased linearly with bioreporter cell density in the soil assay (linear regression on three cell densities spanning 2 × 10⁸ to 1 × 10¹⁰ cells mL⁻¹, *n* = 6 per cell density, R^2^ = 0.993) comparable to the liquid sample assay (same assay plate and conditions, R^2^ = 0.995), implying that bioreporter cells remained active at the rather high cell densities used in the soil assay. In the soil assay, 58% of the bioluminescence signal was retained relative to the liquid assay, indicating an expected loss of signal when soil was used in the assay.

Following one hour incubation with soil test samples, pH (± SE; n ≥ 4) was measured to 7.42 ± 0.01 in blank soil (no bioreporter cells and no inhibitors), 7.42 ± 0.02 in controls (bioreporter cells, no inhibitors), 7.41 ± 0.03 in soil spiked with 3.1 µg DMP g-1 soil, and 7.46 ± 0.04 in soil spiked with 98.4 µg DMP g-1 soil. The pH in the NH_4_^+^-free medium before soil addition was 7.47. Thus, pH remained stable during incubation across test samples and controls, indicating that pH was not a confounding factor, which is essential for direct comparisons between samples.

The soil assay’s ability to detect bioavailable nitrification inhibitors in soil was further confirmed in a proof-of-concept dose-response experiment with the synthetic nitrification inhibitor DMP. DMP progressively inhibited *N. europaea* bioluminescence according to the log-logistic regression model, with an IC_50_ of 0.88 µg DMP g^-1^ d.w. soil (Fig. 4).

**Figure 4.**
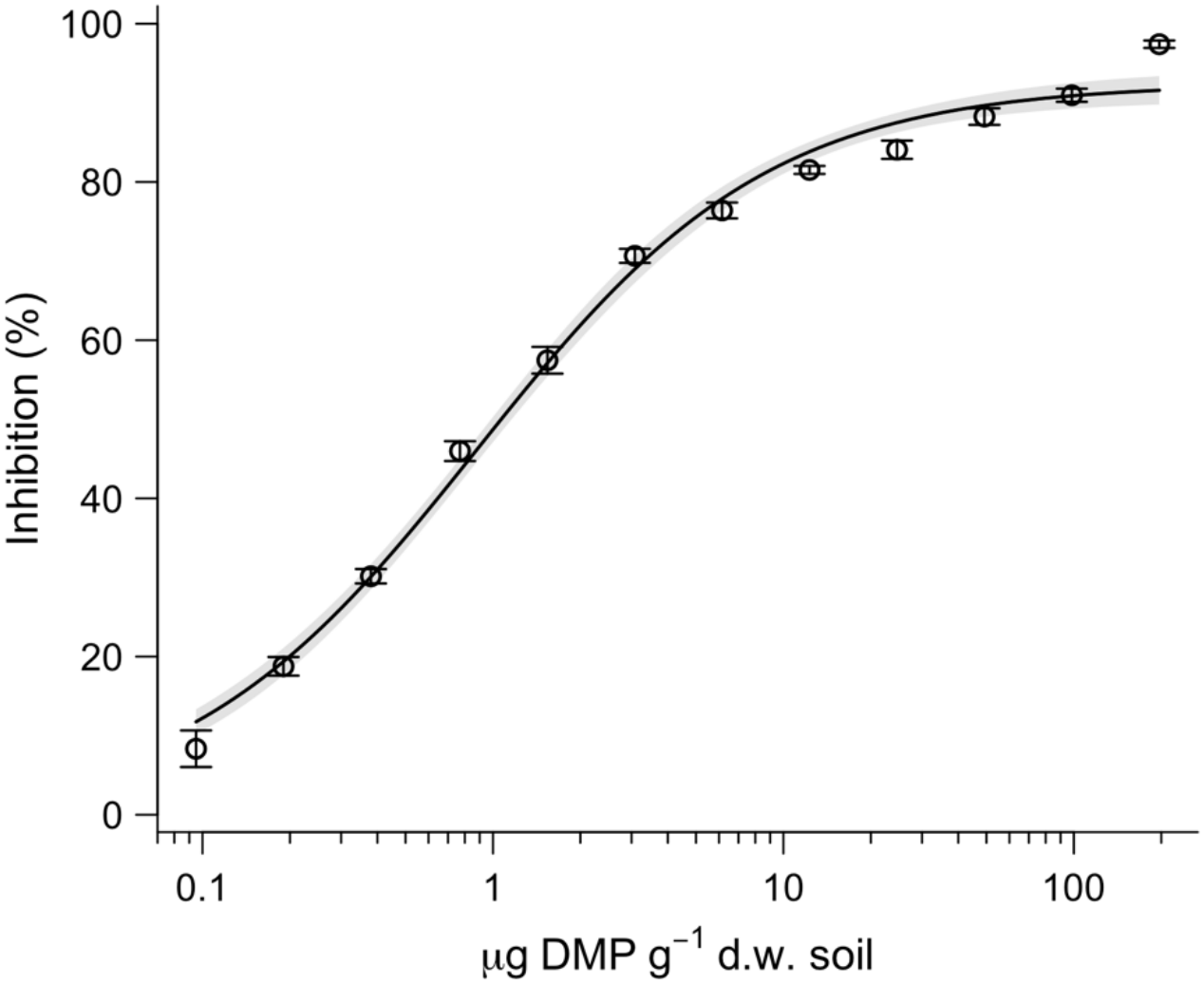
*N. europaea* bioreporter response (bioluminescence inhibition) to dimethyl pyrazole (DMP) in a solid-phase contact assay (*n* = 6). Inhibition (%) was calculated with reference to control soil without DMP. Means ± standard errors are shown. The line represents a log-logistic regression model curve fit ± confidence interval bands (0.95 CI, grey shade).

### BNI phenotyping of wheat lines in rhizosphere soil using the solid-phase contact *N. europaea* bioreporter assay

Ammonium has previously been demonstrated to stimulate BNI activity in some plants, and we therefore optimized the NH_4_^+^-N application rate for BNI phenotyping. The solid-phase contact bioreporter assay successfully discriminated between Roelfs-BNI and the corresponding non-BNI parent line, but only when NH_4_^+^ was applied (Fig. 5). BNI levels (i.e. bioluminescence inhibition relative to no-plant control) in the Roelfs-BNI line were 10.7% (Dunnett’s test, *P* = 0.126), 21.1% (*P* = 0.012), and 22.9% (*P* < 0.001) for the 0, 61.5, and the 123 µg N g^-1^ treatments, respectively, and the Roelfs parent line did not differ from the no-plant control in any of the N treatments (*P* > 0.5). Similar results were obtained for the Vorobey wheat line pair; the previously untested Vorobey-BNI line demonstrated inhibition of the bioreporter (i.e. bioluminescence inhibition relative to no-plant control), but only at the highest NH_4_^+^ dose (Fig. 5). BNI levels were -2.7% (*P* = 0.922), 11.3% (*P* = 0.391), and 26.2% (*P* < 0.001) for the 0, 61.5, and the 123 µg N g^-1^ treatments, respectively, and the parent line did not differ from the no-plant control in any of the N treatments (*P* > 0.1). Ammonium dose (two-way ANOVA, *P* = 0.0267) and wheat line (two-way ANOVA, *P* = 0.0002) affected BNI activity (i.e. bioluminescence inhibition relative to no-plant control) in the rhizosphere samples, and the ammonium effect differed significantly between the wheat lines tested (interaction between the factors Wheat line and NH_4_^+^-dose, *P* = 0.0287), indicating that NH_4_^+^ triggered a genotype-specific BNI response. This was driven by a BNI activity that increased with NH_4_^+^ dose in BNI lines, but not in parent lines (Fig. 5). Based on these results, an N dose of 123 µg NH_4_-N g^-1^ soil was selected for subsequent BNI phenotyping of wheat (see below).

**Figure 5.**
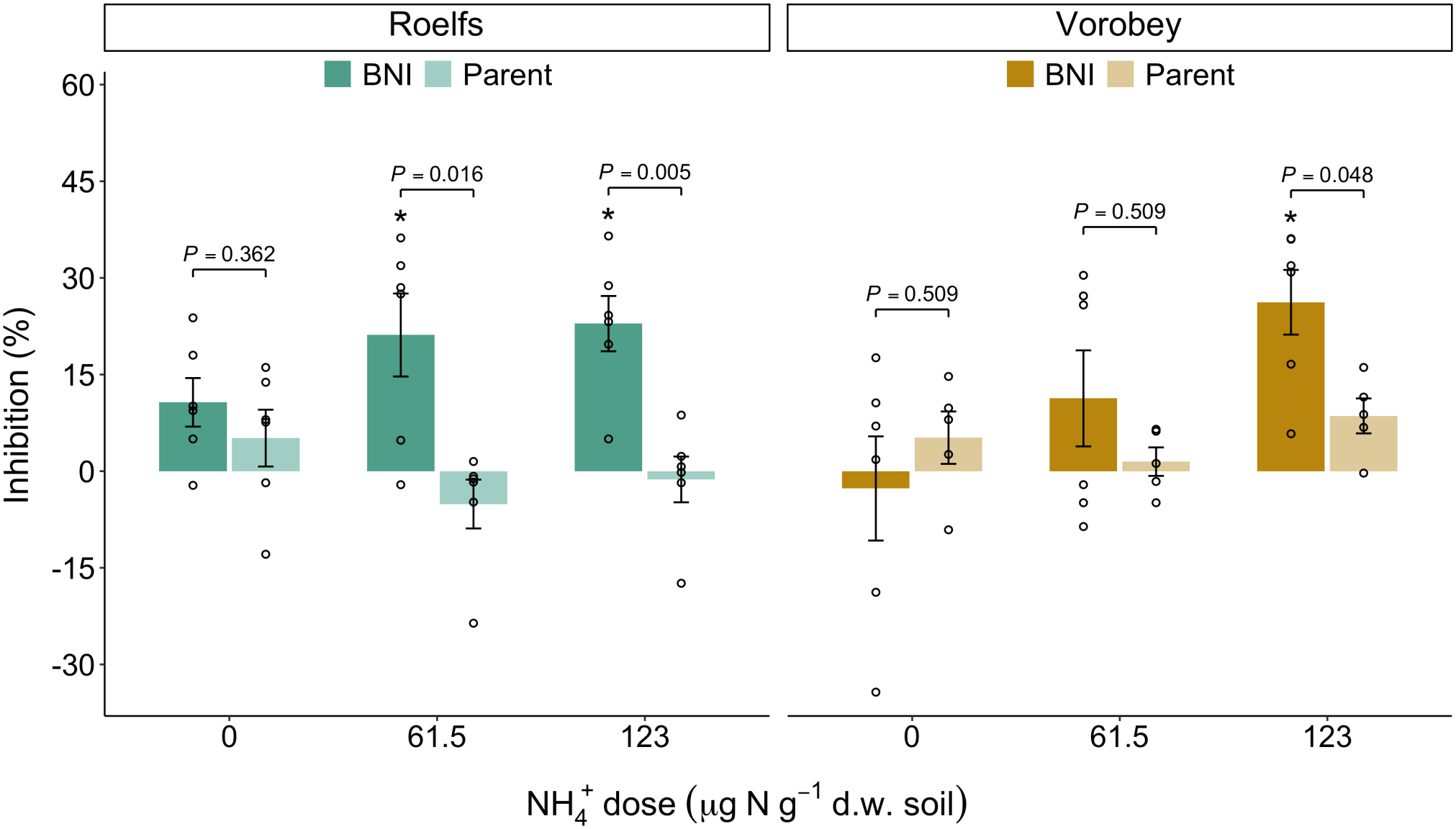
BNI activity measured as inhibition (bioluminescence) of *N. europaea* in rhizosphere soil collected from wheat seedlings (Zadoks 12–13) in response to NH_4_^+^-N application. Roelfs-BNI and Vorobey-BNI (translocation lines with a *L. racemosus* chromosome region) and corresponding non-BNI parent lines were used. Inhibition (%) was calculated with reference to unplanted control soil. Means ± standard error (bars) and individual replicates (circles) are shown (*n* = 6). Asterisks denote wheat lines that differed from the no-plant control (Dunnett’s test, two-sided, *P* < 0.05), and bracket *P*-values are pairwise comparisons between wheat lines (Welch’s *t*-test, Holm-adjusted).

The Roelfs-BNI, which is the most extensively validated BNI-wheat line among lines selected here, and the Roelfs parent line were repeatedly tested in independent experiments to assess the reproducibility of the solid-phase contact *N. europaea* bioreporter assay for BNI phenotyping in rhizosphere soil samples. The Roelfs-BNI line consistently showed significantly higher BNI activity compared to the Roelfs parent line and the no-plant control across three independent experiments (22.9–30.4% inhibition, Fig. S5). Additionally, the soil assay results were reproducible within the same rhizosphere sample; when subsamples of the same rhizosphere samples were assayed independently on two plates, Roelfs-BNI showed 24.0 % inhibition on both plates relative to the unplanted soil control (Fig. S5, lower panels).

The solid-phase contact *N. europaea* bioreporter assay was subsequently used for BNI phenotyping of a broader set of wheat lines with contrasting BNI traits (Table 1). The soil-based BNI phenotyping assay effectively differentiated Vorobey-BNI , Borlaug-BNI, and Navojoa-BNI from their respective parent lines. These two previously untested BNI-wheat lines, Vorobey-BNI and Borlaug-BNI, inhibited the bioreporter by 37.2 and 34.2%, respectively, relative to the no-plant control (*P* < 0.001) and were thus both identified as promising BNI lines, whereas Navojoa-BNI (12.7% inhibition) did not differ from the no-plant control (*P* = 0.305). The Quaiu-BNI did not express any BNI activity either compared to the no-plant control (0.5% inhibition; *P* > 0.9) or its parent line (Fig. 6). Collectively, our data demonstrate that insertion of the same *L. racemosus* chromosome fragment into wheat yielded contrasting wheat BNI phenotypes that most likely depended on the wheat genetic background into which the *L. racemosus* chromosome fragment was introduced. The two Persia lines, previously shown as BNI phenotypes in hydroponics, did not show strong inhibition relative to the no-plant control soil (Fig. 6). However, Persia 44 showed a moderate BNI activity (16.9% inhibition), but did not differ from the no-plant control (*P* = 0.153). Skyscraper, a validated non-BNI line, was confirmed as such (compared to the no-plant control, *P* > 0.9).

**Fig. 6.**
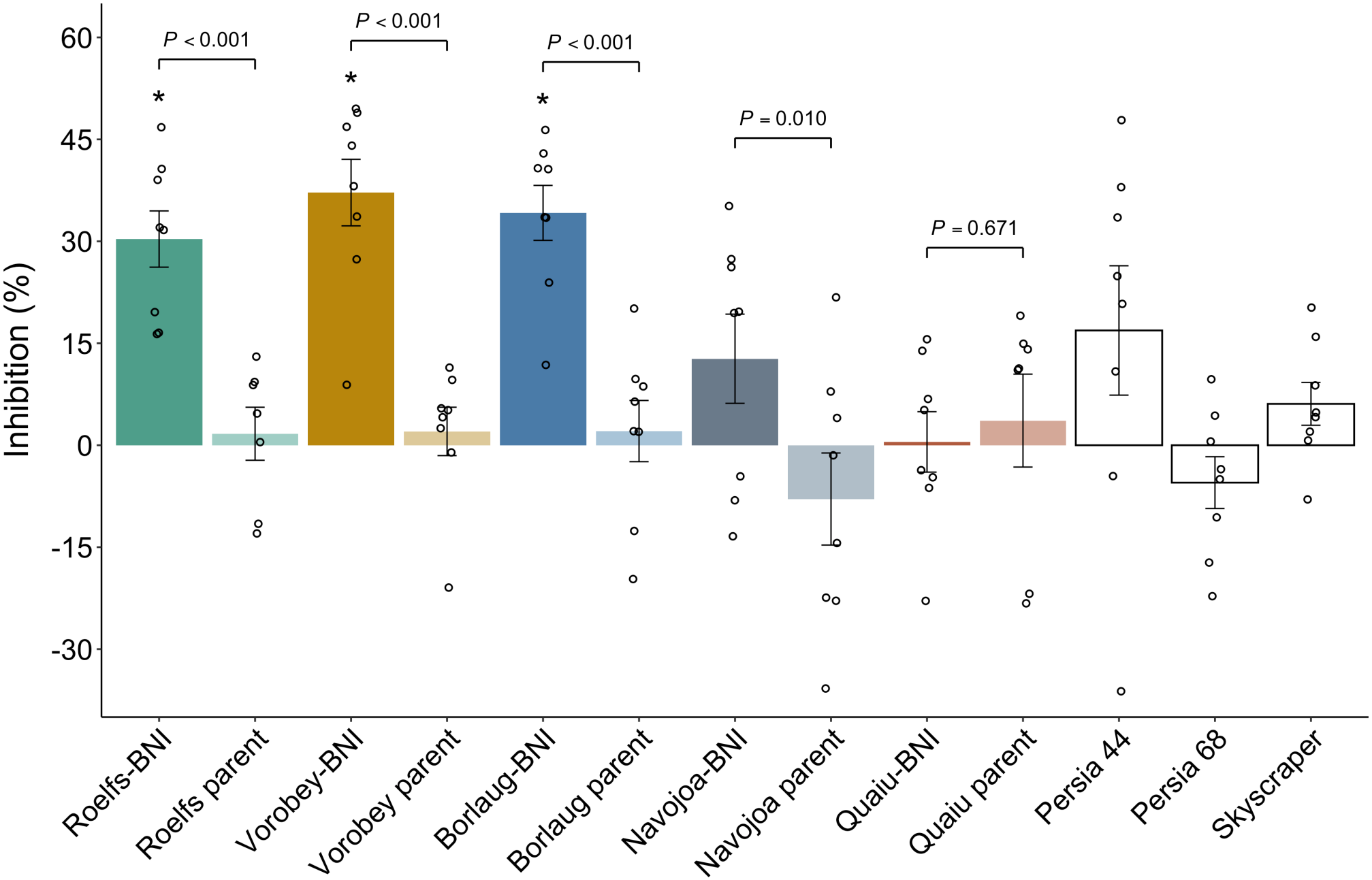
BNI activity measured as inhibition (bioluminescence) of *N. europaea* in rhizosphere soil sampled from 13 contrasting wheat line seedlings (Zadoks 12–13). Inhibition (%) was calculated with reference to unplanted control soil. Means ± standard error and measurements from individual replicates (circles) are shown (*n* = 8). Asterisks denote wheat lines that differed from the no-plant control (Dunnett’s test, two-sided, *P* < 0.05), and planned contrasts comparing each BNI line to its own parent are shown above bars (Holm-adjusted pairwise Student’s *t*-test).

### Hydroponics-based BNI phenotyping of wheat lines using *N. europaea* bioreporter assay for liquid samples

To benchmark our soil-based BNI phenotyping platform, we evaluated several of the same wheat genotypes using a recently developed high-throughput hydroponic platform in which root exudates are collected at Zadoks growth stage 20–23. Under ‘standard’ hydroponic conditions, with root exudates being collected in DI water as reported previously (18), the bioreporter assay did not detect increased inhibition in any of the BNI-wheat lines relative to their respective parent lines, and all tested lines inhibited the bioreporter compared with the no-plant control (Dunnett’s test, *P* < 0.01; Fig. S6A). Hence, we also tested a more time-consuming alternative hydroponics protocol in which root exudates were collected in 1 mM NH_4_Cl, followed by desalting of the exudate collection solution. This alternative protocol resulted in better differentiation of BNI and non-BNI parent wheat lines, although differences were only borderline significant (*P* < 0.1; Fig. S6B), except for the Vorobey-BNI (*P* = 0.047). The two Persia landraces were also included in the hydroponic experiment; Persia 44 inhibited the bioreporter relative to the no-plant control in both media (21.1 % in NH₄⁺ and 20.5 % in water, *P*< 0.001), whereas Persia 68 did so only in water (16.7 %, *P* < 0.001; Fig. S6).

## Discussion

Using a bioluminescent *N. europaea* bioreporter, we first developed a robust high-throughput microtiter plate assay to assess nitrification inhibitors in liquid samples. It is essential to avoid overloading bioreporter cell densities to prevent a decline in cell-specific bioluminescence during the bioreporter incubation phase. The reduced cell-specific bioreporter activity at high cell densities was most likely caused by a partial depletion of dissolved oxygen, which will adversely affect the cell-specific metabolic activity, thereby inhibiting the generation of reducing power (NAD(P)H) required to drive the light-emitting luciferase reaction (22, 50, 51). In addition, partial oxygen depletion would also directly reduce bioluminescence, as O_2_ is one of the reactants in the biochemical reaction catalyzed by luciferase (22, 52). The IC_50_ values obtained for the synthetic nitrification inhibitors DMPP (1.262 ± 0.116 µM) and AT (0.103 ± 0.007 µM) were similar to those reported for previous wild type *N. europaea* bioassays targeting short-term (9 h) inhibition of nitrification activity (IC_50(DMPP)_ = 1.07 µM; IC_50(AT)_ = 0.14 µM) or long-term (8 d) growth (IC_50(DMPP)_ = 2.1 ± 0.7 µM) (21, 53). Although several single-species nitrification inhibition assays already enable high-throughput, *in-vitro* testing of toxic chemicals, including BNIs, in various AOA and AOB species (16–18, 54–56), the *N. europaea* bioreporter assay may potentially be useful for toxicity testing of aquatic environmental samples, especially wastewaters and other eutrophic water bodies with large ‘background’ populations of indigenous ammonia oxidizers.

Based on the bioreporter assay for liquid samples, we subsequently developed a high-throughput solid-phase contact assay to assess bioavailable toxicants (i.e. nitrification inhibitors) directly in soil samples (250 mg), and for the first time we demonstrate that a single-species nitrification inhibition assay can be used to assess the BNI trait directly in rhizosphere soil samples. Thus, utilizing the bioluminescent *N. europaea* bioreporter now allows us to consider rhizosphere soil as the collection medium for root exudates, analogous to using artificial liquid media for exudate collection in hydroponics-based BNI phenotyping (17, 18, 21). Interestingly, the solid-phase contact bioreporter assay differentiated the BNI from the non-BNI wheat genotypes more effectively than the corresponding hydroponics-based assay. The solid-phase contact assay consistently confirmed the Roelfs-BNI phenotype (Fig. S5) and detected BNI activity in two additional novel CIMMYT lines, Vorobey-BNI and Borlaug-BNI (Fig. 6), for which, to our knowledge, no BNI activity has been reported, identifying them as promising candidates from the BNI-wheat breeding program. By contrast, the hydroponics-based BNI phenotyping platform did not discriminate among the same genotypes to the same extent (Fig. S6), especially when root exudates were collected in deionized water as described previously (18) (Fig. S6A). It should be noted that the two tested BNI phenotyping platforms were conducted using plants at different developmental stages (Zadoks 12–13 in soil versus Zadoks 20–23 in hydroponics), contrasting light environments, and different nutrient regimes. The two platforms differed markedly in NH_4_^+^ application, and the hydroponics-based platform was not tested across multiple NH_4_^+^ concentrations. Therefore, we cannot explain the underlying cause(s) of the differences observed between the two BNI phenotyping platforms. However, given that NH_4_^+^ induces phenotypic BNI activity, NH_4_^+^ application in the soil-based approach may have contributed to the better discrimination observed between BNI-wheat and parent wheat lines. Hence, our results may underscore a need for case-by-case optimization of hydroponics-based procedures to the specific plant germplasm being tested. Accordingly, the hydroponics-based BNI phenotyping performed better (i.e., higher ability to differentiate between wheat lines) when root exudates were collected in an NH_4_Cl solution rather than in distilled water, consistent with previous observations (9, 10, 12). This suggests that NH_4_^+^ is an abiotic inducer of phenotypic BNI activity in wheat lines carrying the BNI trait from *L. racemosus,* consistent with previous studies of the Roelfs lines (37, 39). Importantly, the enhanced performance of the soil-based BNI phenotyping platform did not come at the cost of increased workload or decreased sample throughput. A key advantage of the soil-based BNI phenotyping platform is the minimal sample processing required before running the bioreporter assay, compared with hydroponically collected root exudates, which require dehydration of larger sample volumes, resuspension in methanol, subsequent evaporation, and resuspension in liquid, often requiring solvents such as DMSO for *in vitro* bioassays with ammonia oxidizer cultures (16–18, 37). The soil-based BNI phenotyping platform provided a batch throughput of 120 rhizosphere soil samples in 14 days. This included pre-germination of seeds (2 d), plant growth in soil (8 d), and sampling, followed by freeze-drying (2 d), soil weighing (1 d), and bioreporter assay (0.5 d). Overall, this was more time- and work-efficient than the tested high-throughput hydroponics-based pipeline, with a reported batch throughput of 120 exudate samples in 35 days. This included germination and pre-growth of seedlings (7–8 d), hydroponic growth (16 d), freeze-drying (7 d), sample preparation (2 d), and bioassay (2 d), with differences in plant growth stages at sampling accounting for 13–14 days (18).

Hydroponic and soil systems provide profoundly different test conditions that affect plant physiology, sampling matrices (soil vs. hydroponic solutions), and sample processing, which in turn can affect root exudation patterns and root exudate stability (57–59). Further, hydroponics-based methods often rely on extraction steps, organic solvents, and concentration adjustments of root exudates to detect BNI activity in liquid-sample bioassays. These conditions make it challenging to extrapolate how hydroponically collected BNI compounds would be affected in a complex soil matrix. Conversely, soil-based methods introduce highly complex, soil-specific variables, including texture, organic matter content, pH, etc., that will require systematic standardization across contrasting soils in future applications (28, 29, 57). Rapid dissipation of BNI compounds in soil has, for example, been demonstrated (DT_50_ < 1 day for some BNIs in neutral–alkaline soils) to be highly dependent on soil pH (60). However, rather than bypassing these environmental conditions, the soil-based BNI phenotyping platform integrates them. Using soil as the root exudate-trapping medium, the *N. europaea* solid-phase contact assay captures the integrated impacts of realistic exposure to root exudate mixtures as affected by soil sorption and dissipation processes.

The developed *N. europaea* bioreporter assay for rhizosphere soil samples offers an improvement in BNI phenotyping by using a single-species assay that can be readily standardized to directly assess the BNI trait in crop plants as mediated *directly* by bioavailable BNIs in rhizosphere soil. The use of a specific test organism at standardized environmental conditions (e.g. NH_4_^+^, pH, temperature, etc.) thus ensures that differences in bioreporter activity can be attributed exclusively to the toxicity of BNIs present in the analyzed soil samples to the specific bioreporter, implying that results can be compared across studies provided that the same, or at least similar, soils are used. Thereby, the assay is not influenced by the activity of the inherent soil community of AOAs and AOBs. A range of other techniques targeting the abundance or activity of indigenous soil ammonia oxidizers can also be used to assess BNI (61–63), but these techniques are subject to potential confounding factors unrelated to the supply of bioavailable BNIs (7). Furthermore, microbial community composition is in constant flux, implying that nitrifying organisms will differ between studies (64). This is important, as various AOA and AOB are known to respond differently to BNI plants and compounds (16, 54, 65–67). Nevertheless, the use of a single test organism also presents an important limitation, as it neglects the response of native soil nitrifiers (64). *N. europaea* is a relatively rare ammonia oxidizer species in agricultural soil compared to *Nitrosospira spp*. and AOA (68–71). Clearly, field measurements of *in situ* nitrification activity (i.e. gross nitrification), which can be measured via ^15^N isotope techniques, should be considered the ‘gold standard’ for assessing the actual systems-level BNI efficacy of cultivated BNI-crops in farmland soils (72). The developed *N. europaea* bioreporter assay represents a novel tool for BNI researchers that complements existing methods targeting native populations of ammonia oxidizers.

In addition to demonstrating the potential usefulness of the developed rhizosphere soil-based BNI phenotyping platform for germplasm selection in BNI breeding programs, we also show that the *N. europaea* bioreporter solid-phase contact assay can be used to assess the environmental regulation of the BNI trait in plants. Our results strongly indicate that NH_4_^+^-N fertilizer application increased the pool of bioavailable BNIs in rhizosphere soils collected from the Roelfs-BNI and Vorobey-BNI wheat lines (Fig. 5). Despite differences in growth stage, our seedling-stage (Zadoks 12–13) results align with a field study investigating BNI of mature Roelfs-BNI wheat (Zadoks 40–49) measured as inhibition of potential nitrification rates (PNR) (39). In this study, BNI activity (27–32 % inhibition compared to Roelfs parent) was detectable only within seven days of NH_4_^+^ fertilizer application (167 kg N ha^-1^), but was absent in plots that did not receive NH_4_^+^-fertilizer. We propose further exploring the *N. europaea* bioreporter solid-phase contact assay to assess its ability to report environmental regulation of the BNI trait across crop species and growth stages.

### Conclusions and perspectives

Using a bioluminescent *N. europaea* bioreporter in a solid-phase contact assay, we developed a high-throughput, soil-based BNI phenotyping platform that enables rapid and sensitive germplasm selection for BNI-wheat breeding programs under ecologically relevant test conditions. Our BNI phenotyping platform overcomes several limitations of existing hydroponics-based BNI phenotyping platforms and will most likely also be transferable to other crops. We propose that the novel solid-phase contact *N. europaea* bioreporter assay can play an important role in fundamental mechanistic studies of the BNI phenomenon, and its environmental regulation, in soils due to its ability to directly report on the presence of bioavailable BNIs in rhizosphere soil. Hence, the solid-phase contact bioreporter assay may be used as part of a polyphasic approach also targeting the activity, abundance, and diversity of indigenous soil ammonia oxidizers. The *N. europaea* bioreporter solid-phase contact assay may also be useful for studies of soil nitrification inhibition using synthetic or natural nitrification inhibitors.

We further propose exploring the *N. europaea* assays for both liquid samples and soil (i.e. solid-phase contact) as high-throughput, sensitive, standardized test methods for water and soil quality testing and environmental risk assessment. Autotrophic nitrifiers have been widely proposed as a target group for microbial ecotoxicology due to their central role in the global N cycle and their sensitivity to toxic chemicals (64, 71, 73). Indeed, soil nitrifiers play a prominent role as test organisms in soil microbial ecotoxicology, e.g. for the regulatory approval of agrochemicals and veterinary medicines (36, 64, 74). We therefore propose validating the *N. europaea* solid-phase contact assay as a standardized single-species test for ecotoxicological assessment of chemicals to complement the *Arthrobacter globiformis* solid-phase contact assay, which currently constitutes the only available standardized single-species approach for soil toxicity testing based on a prokaryotic test species (64, 75). Finally, we acknowledge that choosing *N. europaea* as a test species has limitations, as it does not represent a dominant AOB species in agricultural soils. However, transgenic AOB bioreporters have so far exclusively been constructed in *N. europaea* or related *Nitrosomonas* species (22, 23, 76), highlighting the limited options available. Hence, we recommend constructing recombinant whole-cell bioreporter strains across a broader taxonomic range of AOB and AOA species.

### CRediT authorship contribution statement

**Jonathan L. Sølve:** Writing – original draft, Writing – review & editing, Visualization, Validation, Methodology, Investigation, Formal analysis, Conceptualization. **Annika G. Eising:** Writing – review & editing, Investigation. **Iván Jáuregui:** Writing – review & editing, Investigation. **Han Liu:** Investigation. **Charlotte V. Holm:** Investigation. **Kenneth M. Ordenana:** Writing – review & editing, Investigation. **Mette H. Nicolaisen:** Writing – review & editing, Supervision. **Cécile Gubry-Rangin:** Writing – review & editing, Supervision, Funding acquisition. **Hans Thordal-Christensen:** Writing – review & editing, Supervision, Funding acquisition. **Kristian K. Brandt:** Writing – review & editing, Supervision, Funding acquisition, Conceptualization, Resources.

### Declaration of competing interest

The authors declare no competing interests.

## Acknowledgements

This work was supported by the Novo Nordisk Foundation (NNF) under the project Biological Nitrification Inhibition (BioNI) (Grant No. NNF22SA0078638. IJ acknowledges additional support from the Navarre Government (Atracción de Talento Senior Andía) and the Spanish State Research Agency (AEI) through Grant PID2023-151423NA-I00, funded by MICIU/AEI/10.13039/501100011033. CGR acknowledges additional support from a Royal Society University Research Fellowship (URF150571). We would like to acknowledge the International Maize and Wheat Improvement Center (CIMMYT, Texcoco, Mexico) for providing seeds of the spring wheat cultivars used in this study and Sejet Plant Breeding for providing the LG Skyscraper.

## Data availability

Data will be made available upon request.

## SUPPLEMENTAL MATERIAL

### Supplemental Methods

#### Text S1: Ammonia-oxidizing bacteria (AOB) culture and bioassay media

The autotrophic AOB medium contained (L^-1^ MilliQ water): 0.5 g (NH_4_)_2_SO_4_ (7.56 mM NH_4_^+^), 0.2 g of KH_2_PO_4_, 20 mg of CaCl_2_ ⋅ 2H_2_O, 40 mg of MgSO_4_ ⋅ 7H_2_O, 0.42 g of NaHCO_3_ (5 mM), 4.77 g of HEPES (20 mM, CAS number.: 7365-45-9), 3.8 mg of FeNaEDTA (CAS number.: 15708-41-5), 1 µg phenol red, 25 mg kanamycin and 1 mL trace element solution (L^-1^ MilliQ water: 8 mL 12.5M HCl, 30 mg H_3_BO_3_, 100 mg MnCl_2_ ⋅ 4H_2_O, 190 mg CoCl_2_ ⋅ 6H_2_O, 24 mg NiCl_2_ ⋅ 6H_2_O, 2 mg CuCl_2_ ⋅ 2H_2_O, 144 mg ZnSO_4_ ⋅ 7H_2_O and 36 mg Na_2_MoO_4_ ⋅ 2H_2_O).

The medium was adjusted to pH 7.8 using 5M NaOH and used for batch cultures of the bioluminescent (*luxAB*) Nitrosomonas *europaea* bioreporter. The medium used in the bioassay (NH_4_^+^-free medium) for resuspending cells, preparing NH_4_^+^ solution, and dissolving test compounds or root exudates in (liquid sample assays) was prepared as described above (AOB medium) with the exceptions that (NH_4_)_2_SO_4_ was omitted, the HEPES concentration was increased to 40 mM (9.54 g L^-1^), and pH was adjusted to 7.5. The two latter adjustments were to increase the buffering capacity of the medium within the optimal pH range (pH 7.3 – 7.5) for bioluminescence activity (1).

#### Text S2: Cell enumeration by epifluorescence microscopy

The absolute cell density (cells mL^-1^) was estimated via acridine orange cell staining followed by cell counting in a fluorescence microscope (Axioplan 2 imaging, Zeiss, Oberkochen, Germany) as described by Hesselsøe and Sørensen (2) with the modification that NH_4_^+^-free medium was used instead of phosphate-buffered saline. In brief, cells were mounted on a 0.2 µm black polycarbonate membrane filter (Whatman, Cyclopore) using vacuum filtration, and the filters were floated on acridine orange (0.04% w/v) and formaldehyde (1% v/v) solution for 2 min for cell staining. To remove excess dye filters were floated on Milli-Q water for 2 min twice. Filters were dried at room temperature (22 °C) on blotting paper, and subsequently mounted on glass slides with emulsion oil, and cells were counted in 10 randomly selected viewing frames under a fluorescence microscope.

#### Text S3: Homogeneity of soil ammonium following inorganic N fertilization

The applied dose of (NH_4_)_2_SO_4_ (123 mg NH_4_^+^-N kg⁻¹ soil unless otherwise noted) corresponded to a field application rate of 400 kg N ha⁻¹, assuming a plough depth of 25 cm and a bulk density of 1.3 g cm⁻³. To apply N, soil was spread thinly in a clean tray and sprayed evenly with (NH_4_)_2_SO_4_ solution while continuously weighing the tray. To verify uniform distribution, subsamples were taken from eight randomly selected spots within the treated soil, and 2M KCl-extractable ammonium concentration was measured via a colorimetric salicylate-based assay (3). The ammonium concentration averaged 121.2 mg NH_4_^+^-N kg⁻¹ soil (+/-5.3 SD). At the time of soil sampling, the NH_4_^+^ concentration in the unplanted control pots was 17.1 ± 0.4 (SE) µg NH_4_^+^-N g^-1^ d.w. soil.

### Supplemental figures

**Figure S1.**
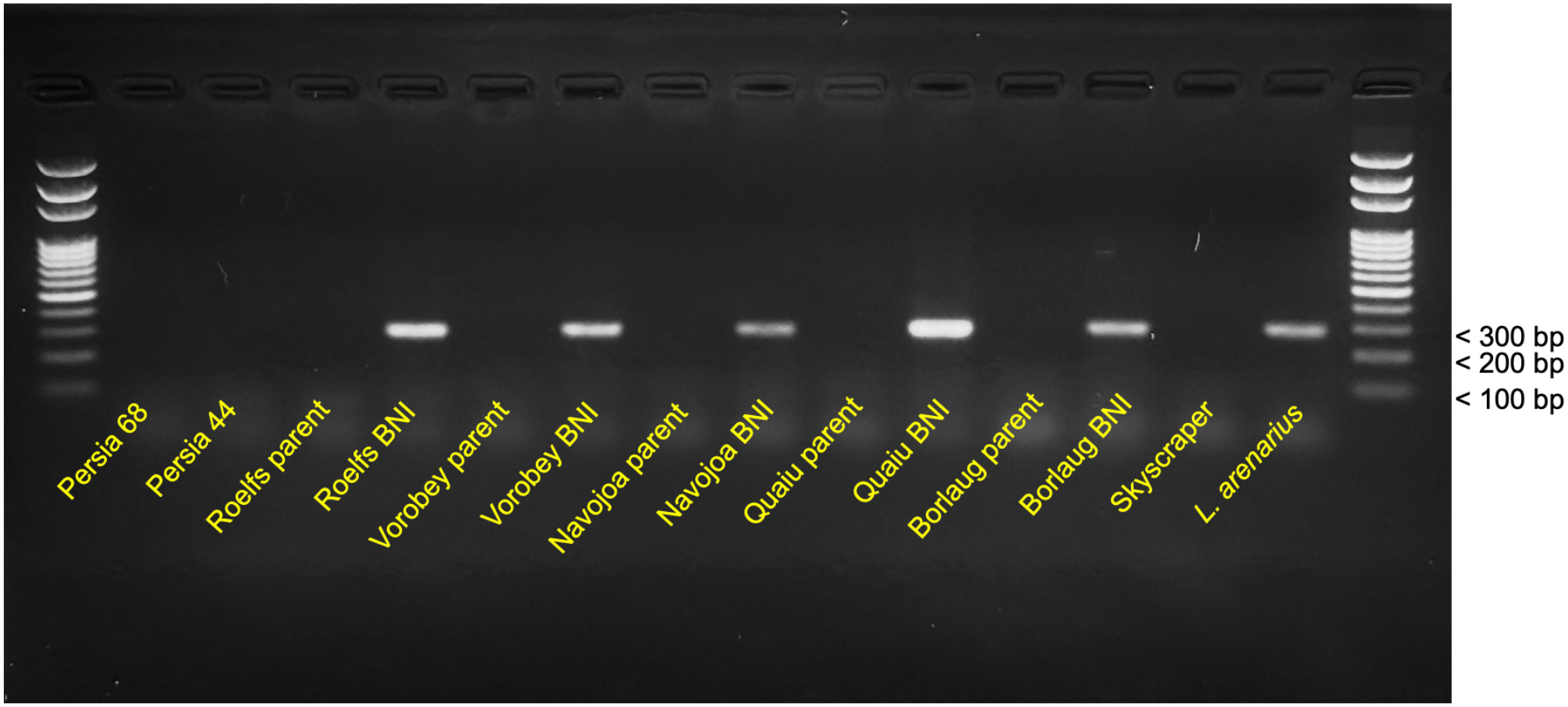
The presence or absence of *Leymus* genes in the *L. racemosus* translocation BNI-wheat lines and parent (no translocation) wheat lines. PCR products from the Lr 1-21 marker (284 bp) were visualized on an agarose gel after electrophoresis using genomic DNA extracted from leaves of each wheat line. Genomic DNA from *L. arenarius* (a species related to *L. racemosus*) was used as a positive control.

**Figure S2.**
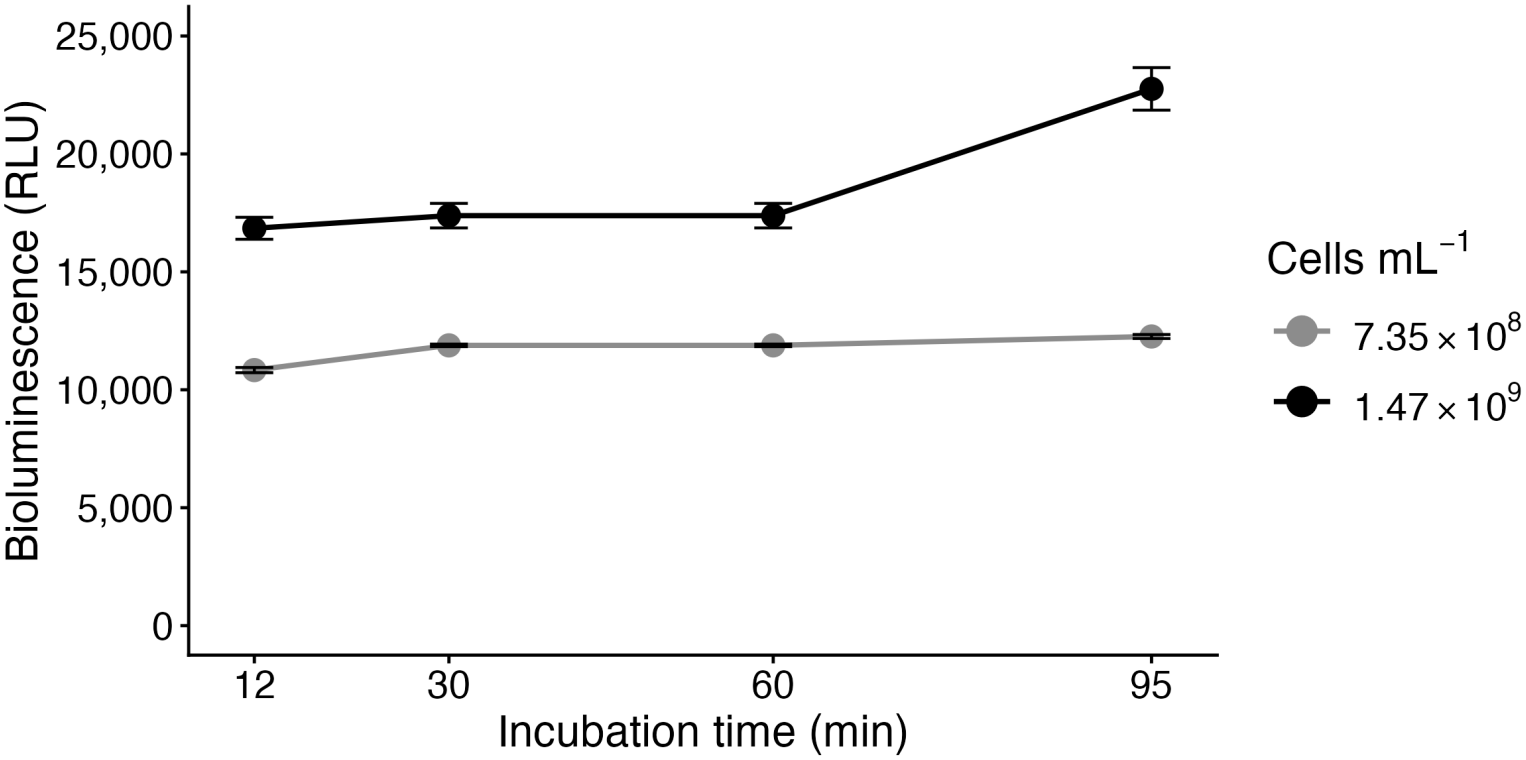
Bioluminescence of *N. europaea* bioreporter cells at two cell densities in control assays (no inhibitors) measured after different incubation times. Means ± standard errors (*n* = 6) are shown.

**Figure S3.**
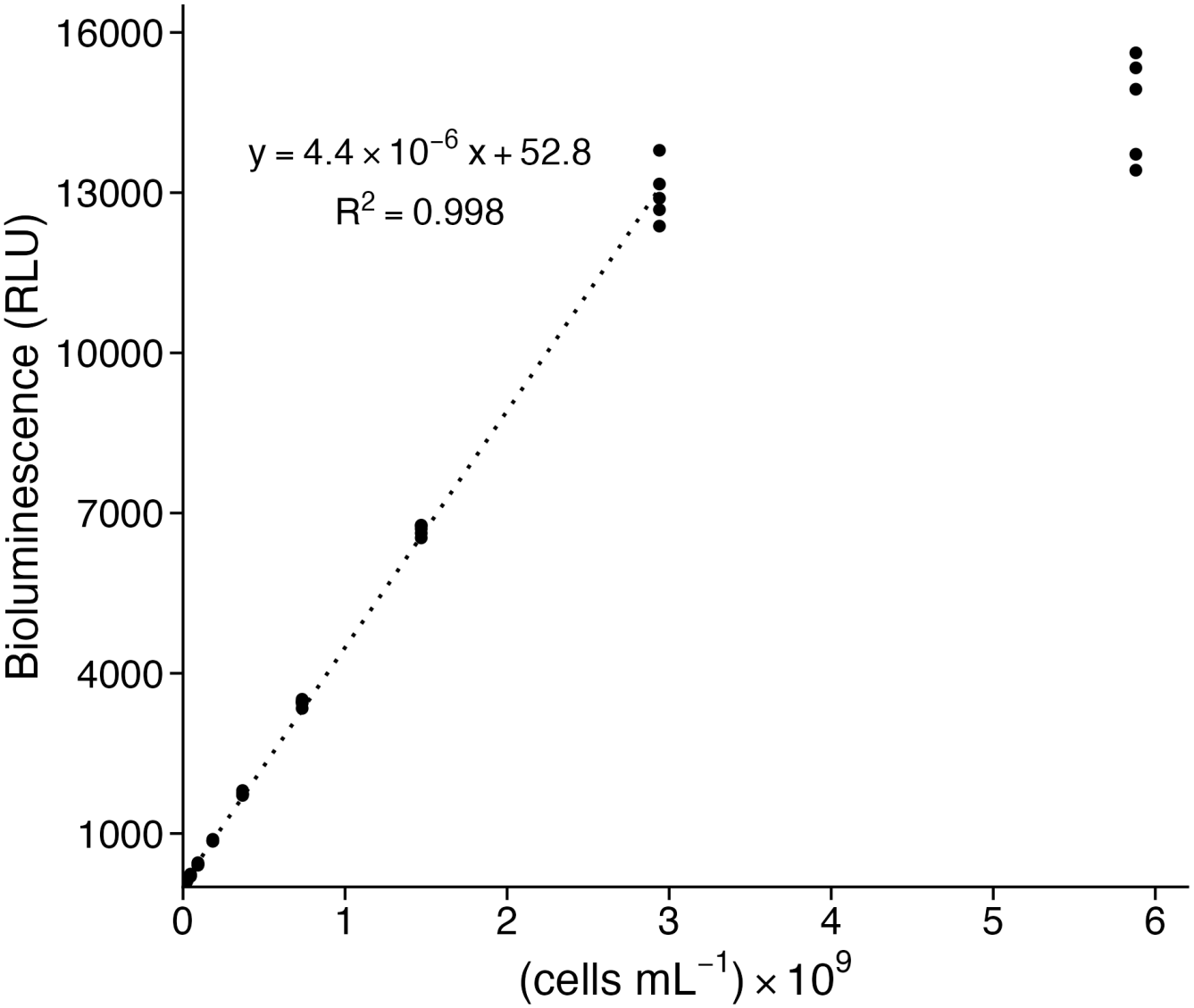
Influence of cell density on *N. europaea* bioreporter activity (bioluminescence) in the absence of inhibitors in liquid sample assays. Correlation between bioluminescence (relative light units, RLU) and cell density in assays with no inhibitors (individual replicates are shown, *n* = 5); the line represents the linear regression fit for cell densities ≤ 2.94 × 10^9^ cell mL^-1^.

**Figure S4.**
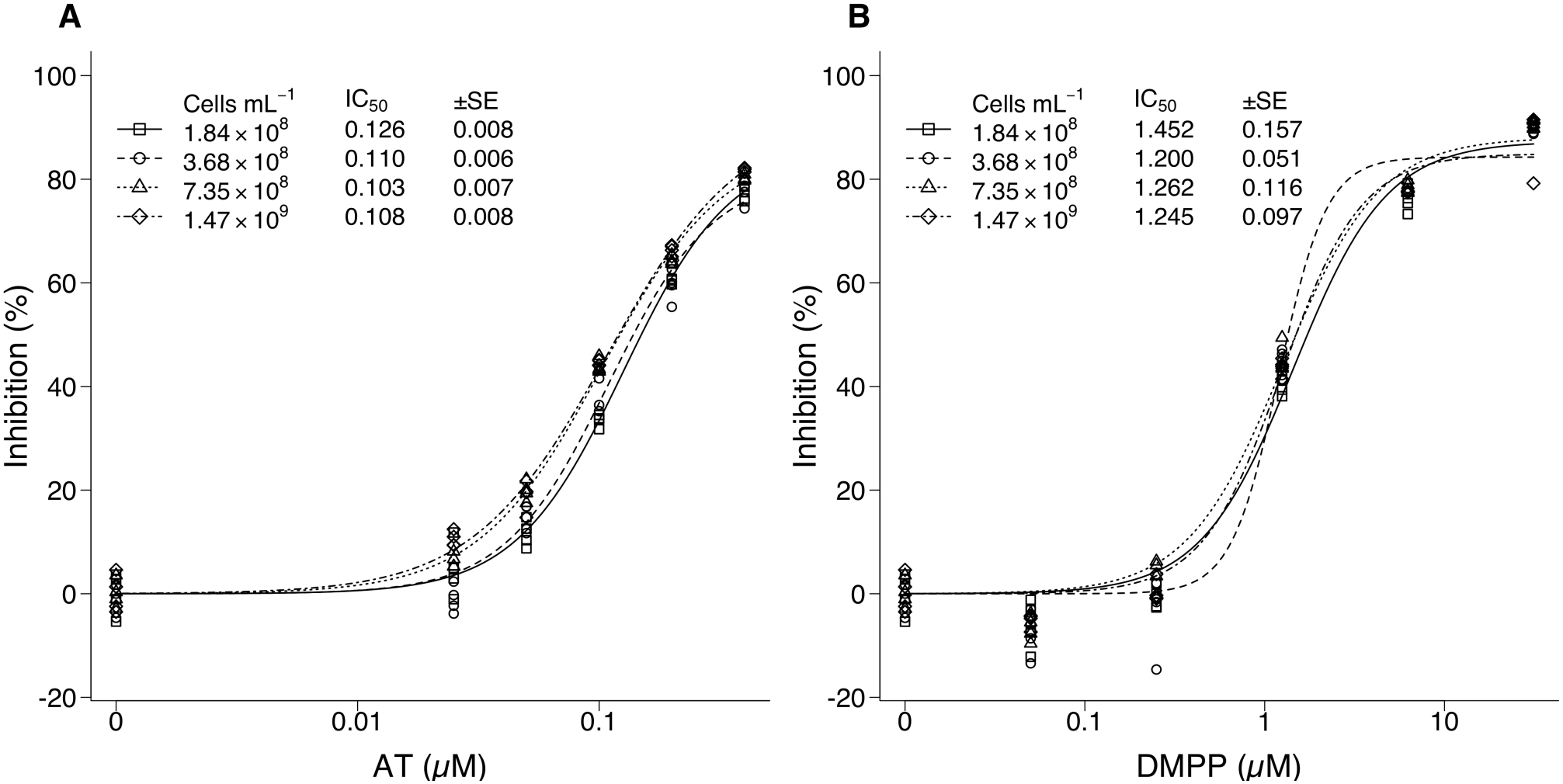
Influence of *luxAB N. europaea* cell density on dose-response curves using synthetic nitrification inhibitors in liquid sample assays. Inhibitors allylthiourea (AT) (**A**) and dimethyl pyrazole phosphate (DMPP) (**B**) were tested at doses between 0 – 0.4 µM and 0 – 31.25 µM, respectively, at four different cell densities in the final assay volume. Assays were carried out in 96-well plates and incubated for 1 h before measuring bioluminescence. Inhibition (%) was calculated from bioluminescence measurements in assays with AT or DMPP relative to controls with no inhibitors added. Single-well measurements are shown, *n* = 4. Lines represent log-logistic model curve fits.

**Figure S5.**
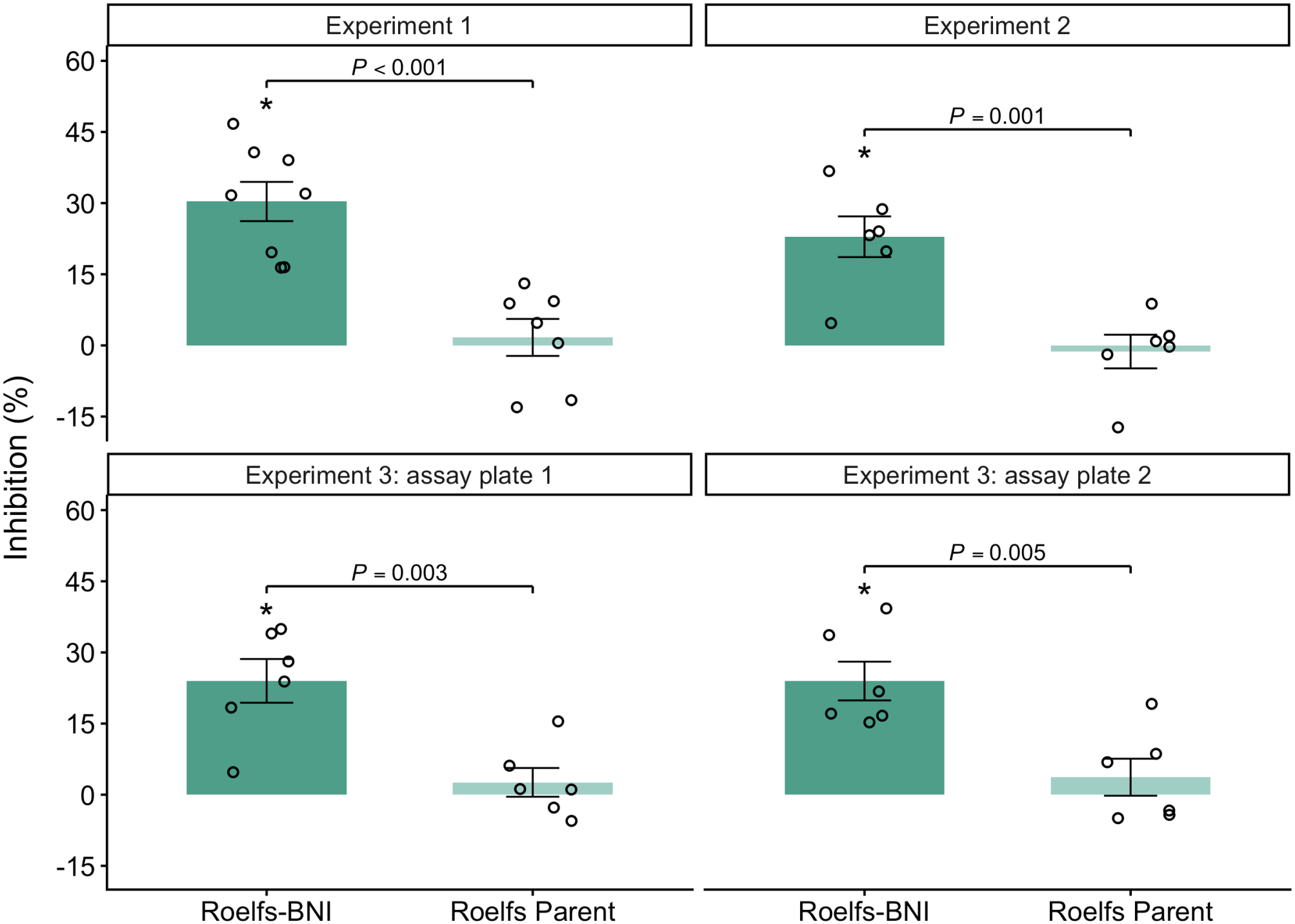
BNI activity measured as inhibition (bioluminescence) of *N. europaea* in rhizosphere soil sampled from wheat seedlings (Zadoks 12–13). Experiments 1 and 2 (upper panels) are the same data as presented in the main article figures 5 and 6. Experiment 3 (lower panels) is an additional experimental repetition, in which subsamples from the same rhizosphere sample were run in two separate replicates (assay plates 1 and 2). Inhibition (%) was calculated from bioluminescence measurements with reference to unplanted control soil. Means ± standard error (*n* = 8, Experiment 1; *n* = 6, Experiments 2 and 3) and individual replicates (circles) are shown. Asterisks denote wheat lines that differed from the no-plant control (Dunnett’s test, two-sided, *P* < 0.05), and pairwise comparisons between Roelfs-BNI and parent lines (*t*-tests) are shown above bars.

**Figure S6.**
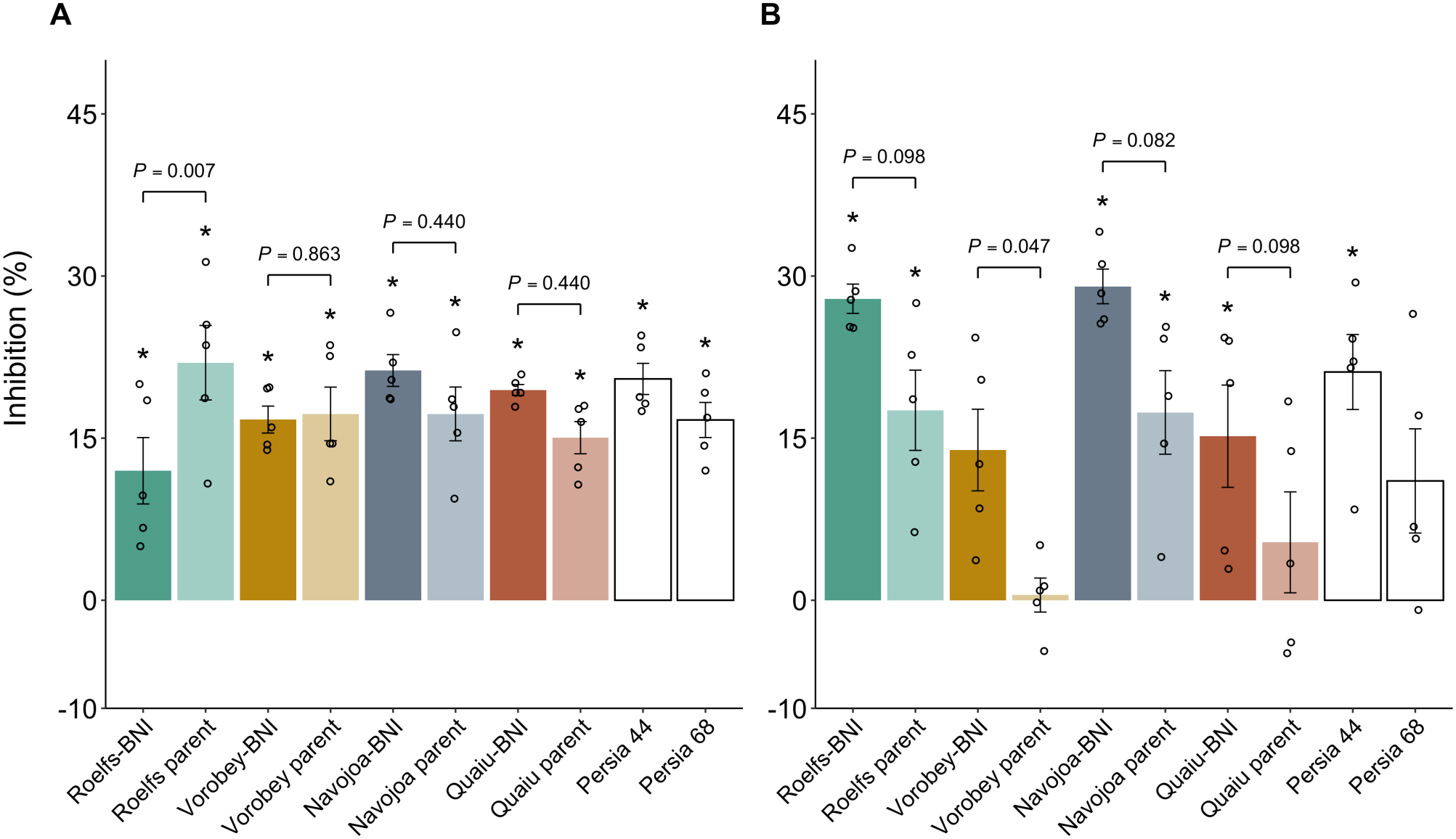
BNI activity measured as inhibition (bioluminescence) of *N. europaea* in root exudate solutions obtained from 10 contrasting hydroponically grown wheat lines (Zadoks 20-23). Inhibition (%) was calculated from bioluminescence measurements with reference to no-plant controls. Root exudates were sampled in either (**A**) deionized water or (**B**) 1 mM NH_4_Cl. Means ± standard error (bars) and individual biological replicates (circles) are shown (*n*=5). Asterisks denote wheat lines that differed from the no-plant control (Dunnett’s test, two-sided, *P* < 0.05), and planned contrasts comparing each BNI line to its own parent are shown above crossbars (Holm-adjusted pairwise Student’s *t*-test).

## Notes

### Competing Interest Statement

The authors have declared no competing interest.

